# m6A enhances spliceosomal vulnerability and innate immune activation in MYC-driven Triple Negative Breast Cancer

**DOI:** 10.64898/2026.12.16.774198

**Authors:** Lucia Coscujuela Tarrero, Giorgia Garbeglio, Anna de Polo, Simone Maestri, Mattia Furlan, Mattia Pelizzola

## Abstract

Cancer cells depend heavily on sustained and precise RNA processing, and this dependence becomes a therapeutic vulnerability when splicing is perturbed. Spliceosome-targeted therapies exploit this vulnerability, but their clinical translation has been hampered by toxicity and a narrow therapeutic window tied to the presence of pre-existing spliceosomal mutations. Triple-negative breast cancer represents a compelling context in which to revisit this therapeutic strategy. Its transcriptional landscape is dominated by MYC overactivation, which amplifies RNA processing demands and sensitizes cells to splicing perturbation. In this setting, splicing inhibition has been shown to trigger accumulation of double-stranded RNA (dsRNA) and activation of innate immune signaling, an underexplored vulnerability with potential therapeutic relevance. We reasoned that this response could be amplified by co-targeting the m6A epitranscriptome, motivated by the role of m6A in RNA fate and its involvement in dsRNA immunogenicity. We showed that combined genetic or pharmacological inhibition of splicing and m6A deposition produces a disproportionate accumulation of dsRNA beyond what either perturbation achieves alone, unleashing innate immune activation. In addition, this combination suppresses MYC expression, engaging MYC-dependent cytostasis and senescence as downstream tumor-suppressive mechanisms. Together, these findings support a combination strategy that co-targets the spliceosome and the m6A epitranscriptome in triple-negative breast cancer - two interconnected vulnerabilities of a dysregulated transcriptional program - with the potential to enhance efficacy while expanding the therapeutic window beyond what splicing inhibition alone can achieve.

## Introduction

Breast cancer represents a significant global health challenge, ranking as the second most common cause of cancer-related mortality in women^1^. Among the subtypes of breast cancer (BC), triple-negative breast cancer (TNBC) stands out as the most aggressive and clinically challenging form, characterized by poor prognosis and limited treatment options. Unlike other BC subtypes, such as the hormone receptor-positive or the HER2-enriched, TNBC lacks effective targeted therapies, making the identification of novel molecular vulnerabilities critical^2^. One such vulnerability lies in the recurrent amplification and overexpression of the MYC oncogene, particularly c-MYC, which is significantly more prevalent in TNBC than in other BC subtypes^3^. MYC-driven TNBCs exhibit unique molecular and phenotypic features, including increased transcriptional activity and profound alterations in RNA processing. Notably, recent studies have shown that MYC overactivation in TNBC imposes a substantial burden on a key machinery involved in RNA processing, the spliceosome. In fact, the transcriptional surge driven by MYC introduces spliceosomal stress, creating a functional dependency on optimal splicing activity for the survival of tumor cells. Several spliceosomal components including BUD31, associated with the SF3B1 subunit of the U2 snRNP complex, have been identified as synthetic lethal with MYC hyperactivation^4^. Similarly, pharmacological inhibitors like pladienolides, which target the SF3B complex, have shown efficacy in disrupting the survival of these cancer cells by exploiting their spliceosomal vulnerability^5^. Recent studies have clarified the underlying molecular mechanisms and expanded this concept further, demonstrating that the disruption of RNA processing due to spliceosome inhibition leads to the accumulation of mis-spliced and intron-retaining transcripts in the cytoplasm. These aberrant RNAs can form double-stranded RNA (dsRNA) species that are sensed by pattern recognition receptors such as RIG-I and MDA5, activating an innate immune response (IIR) characterized by interferon signaling and apoptotic pathways^6^. This phenomenon suggests a dual therapeutic potential for spliceosome-targeted therapies: direct impairment of cancer cell survival and stimulation of anti-tumor immunity. MYC has also been shown to influence alternative splicing (AS), reprogramming the spliceosome to favor inclusion of alternative exons with weak 5′ splice sites^7^. Such alterations in splicing patterns can drive oncogenic phenotypes and contribute to therapy resistance. This dependency on precise RNA processing makes TNBC cells especially susceptible to splicing-targeted therapies (STTs), which can selectively impair the survival of cancer cells. However, a major therapeutic challenge remains: how to enhance the specificity and efficacy of STTs while minimizing systemic toxicity associated with broad disruption of RNA splicing^8^.

A promising avenue to refine this approach involves exploring the role of post-transcriptional RNA modifications in modulating spliceosomal vulnerability. Among over 100 known RNA modifications^9^, N6-methyladenosine (m6A) is the most prevalent mRNA internal modification, shaping RNA fate in physiological and disease conditions^10^. m6A marks are deposited by the methyltransferase METTL3 and decoded by a range of reader proteins thereby modulating RNA splicing, stability, localization, and translation. Recent studies have revealed that METTL3 knockdown (KD) leads to widespread changes in alternative splicing, affecting thousands of genes. In the context of breast cancer, m6A has been found to be deposited on transcripts encoding key regulators, such as MYC itself, often in proximity of splice site boundaries^11^. Indeed, a recent study demonstrated that METTL3 and c-MYC physically interact in TNBC cells, implicating a role for the m6A machinery in the regulation of MYC-driven transcriptional and splicing programs^12^. Furthermore, emerging evidence indicates that RNA modifications such as m6A, pseudouridine (Ψ), and adenosine-to-inosine (A-to-I) editing can modulate the detection and immunogenicity of dsRNA. In particular, m6A has been shown to suppress innate immune responses by linearizing transcripts and preventing dsRNA recognition^13–15^.

These observations raise the intriguing possibility that epitranscriptomic changes may influence the extent to which MYC-driven cancers depend on the spliceosome, and how they respond to its perturbation. Targeting the m6A pathway could enhance the therapeutic impact of splicing inhibitors or increase their selectivity toward MYC-driven tumors. In this study, we investigate the interplay between MYC hyperactivation, spliceosomal vulnerability, and m6A in TNBC, using the aggressive MYC-driven SUM159 TNBC cell model. We uncover how disrupting m6A deposition through METTL3 depletion or inhibition impacts cell viability, innate immune activation, and response to splicing perturbation, shedding light on novel epitranscriptomic mechanisms that could be leveraged for therapeutic intervention.

## Results

### Characterization of spliceosomal vulnerability in SUM159 cells

To assess the impact of splicing perturbation in MYC-driven breast cancer, we first targeted the spliceosomal factor BUD31 in TNBC SUM159 cells. We selected this model because SUM159 cells display markedly higher MYC expression compared to most breast cancer cell lines, as reported by DepMap (Supplementary Figure 1), making them an ideal system to study spliceosomal vulnerability in a MYC-dependent context. Spliceosome inhibition was achieved via CRISPRi-mediated knockdown (KD) of the spliceosomal component BUD31. Out of two independent sgRNAs tested, the guide demonstrating the highest efficiency - achieving 69% and 89% silencing at the RNA and protein levels, respectively (Figure 1A and Supplementary Figure 2) - was selected for downstream experiments. Consistent with previous reports, BUD31 depletion significantly reduced cell viability in SUM159 cells (60% reduction, P < 0.05 Figure 1B). To exclude the potential involvement of off target effects, we leveraged the pharmacological inhibition of the spliceosome with Pladienolide B (PladB), which inhibits the SF3B1 subunit of the U2 snRNP disrupting branch-point recognition and spliceosome assembly^16^. Similarly to BUD31 KD, splicing impairment with PladB at a concentration of 7 nM reduced the viability by 48% P < 0.05 (Figure 1C), confirming SUM159 cells’ high sensitivity to spliceosome disruption. As expected, the treatment resulted in marked dysregulation of RNA processing as measured by RNA-seq. Specifically, we observed an increase in the number of genes showing an intronic signal (Supplementary Figure 3), accompanied by a global decrease in the Intron Jaccard Index (Wilcoxon test, P < 1.3e-113 for both replicates - Figure 1D). This was associated with 1067 switching isoforms, predominantly driven by alternative transcription start and termination sites and significantly enriched in intron retention and multiple exons skipping (Figure 1E). In line with previously reported findings^4^, these data validated SUM159 as a suitable model to investigate spliceosomal vulnerability.

**Figure 1.**
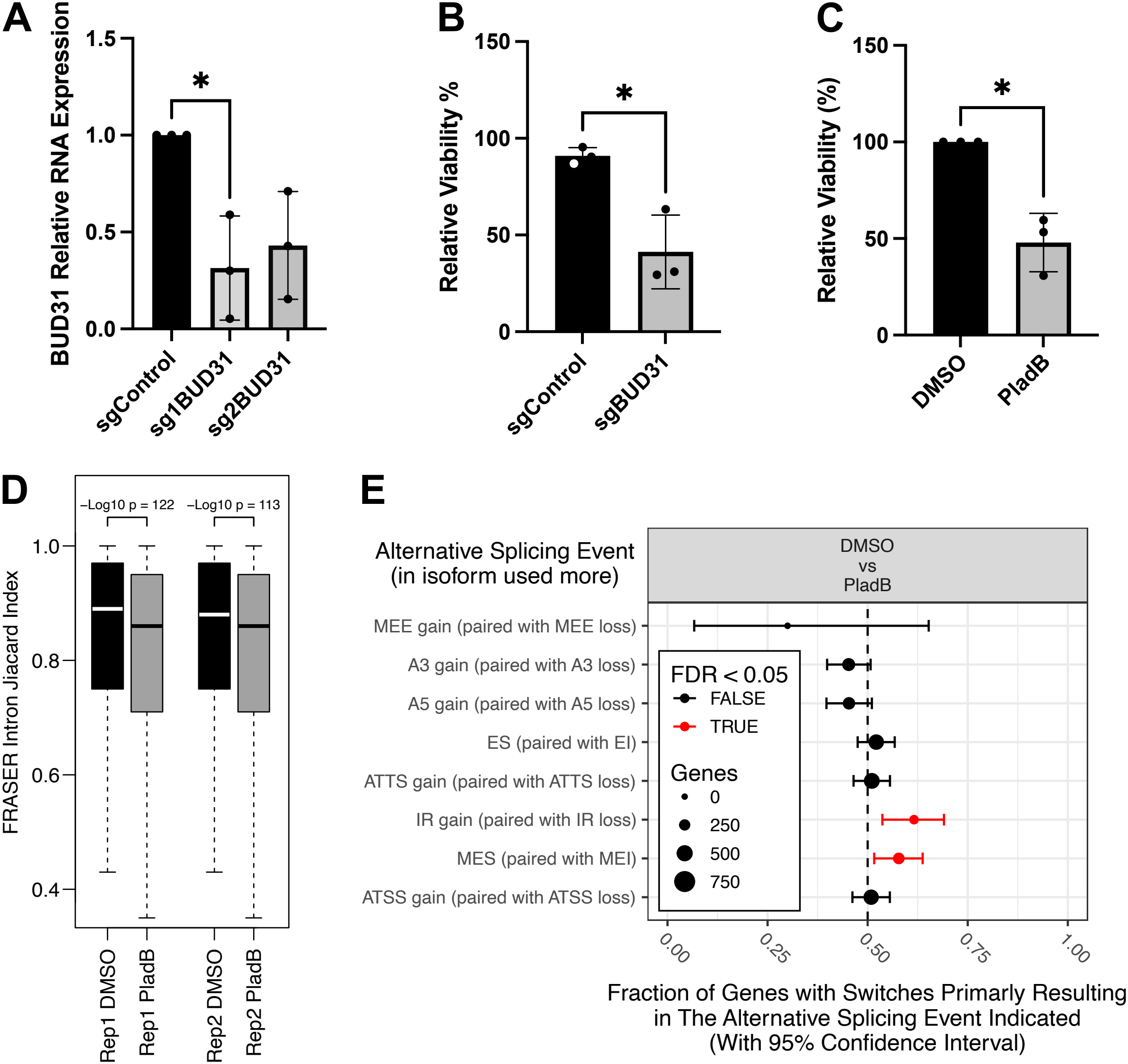
Cellular and transcriptional consequences of genetic and pharmacological splicing perturbation. (A) Relative BUD31 mRNA expression in sgControl cells and cells expressing two independent sgRNAs targeting BUD31 (sg1BUD31 and sg2BUD31). BUD31 expression was quantified relative to the sgControl condition, which was set to 1. Data represent three biological replicates, error bars indicate one standard deviation, and the asterisk indicates statistical significance (∗ p < 0.05) determined by a Student’s t-test against the sgControl condition. (B) Relative cell viability of sgControl and sgBUD31 cells. Viability was assessed via SRB luminescence after 72 h of doxycycline treatment and normalized to the sgControl condition. Data represent three biological replicates, error bars indicate one standard deviation, and the asterisk indicates statistical significance (∗p<0.05) determined by a Student’s t-test against the sgControl condition. (C) Relative cell viability of cells treated with vehicle control (DMSO) or Pladienolide B (PladB). Viability was assessed via SRB luminescence after 72 h of treatment and normalized to the DMSO treated condition. Data represent three biological replicates, error bars indicate one standard deviation, and the asterisk indicates statistical significance (∗p<0.05) determined by a Student’s t-test against the sgControl condition. (D) Box plots of the FRASER intron Jaccard index across two biological replicates (Rep1 and Rep2) comparing DMSO and PladB treated cells. Center lines indicate medians, box limits indicate interquartile ranges (IQR), and whiskers extend to the most extreme data points within 1.5×IQR. The −log10 Wilcoxon test p-values for selected comparisons are reported. (E) Fraction of genes with isoform switches primarily resulting in the indicated alternative splicing event in PladB versus DMSO treated cells. Dots indicate the number of genes, horizontal error bars represent 95% confidence intervals, dot size corresponds to the number of genes, and red coloring denotes statistical significance (FDR < 0.05).

### m6A depletion enhances spliceosomal vulnerability

To investigate the impact of simultaneously disrupting the m6A machinery and the spliceosome on spliceosomal vulnerability in SUM159 cells, we combined depletion of the m6A writer METTL3 with silencing of the spliceosomal factor BUD31. We hypothesized that concurrent impairment of these two RNA-processing pathways would exacerbate cellular sensitivity compared with perturbation of either pathway alone. The ability to efficiently knock down METTL3 using two independent sgRNAs, individually and in combination with BUD31, was confirmed at both the RNA and protein levels (Figure 2A and Supplementary Figure 2), and the best-performing guide was selected for downstream experiments. While METTL3 depletion alone had no detectable effect on cell growth, its combination with BUD31 silencing resulted in a marked reduction in cell viability compared with either single perturbation (77% reduction, P < 0.01 - Figure 2B). Complementing the genetic approach, we treated SUM159 cells with the selective METTL3 inhibitor STM2457 - which blocks the protein’s catalytic activity, thereby preventing deposition of m6A marks on mRNA - and with PladB at 3.5nM. While STM2457 had a minor effect on viability (5.67% compared to DMSO) and PladB alone halved cells’ viability (57,41% compared to DMSO), their combination induced a stronger additive cytotoxic effect compared to either drug alone (Figure 2C; 80.57% efficiency, P < 0.01 when compared to DMSO, 79.40% STM2457 and 54.38% efficiency, P < 0.05 when compared to PladB). Elisa and immunofluorescence analyses confirmed that METTL3 impairment effectively reduced global m6A levels, both in the single and in the combined treatment, suggesting that the cytotoxic effect is linked to m6A depletion. Interestingly also PladB significatively reduced m6A levels suggesting that the global reduction in m6A is not sufficient to explain the stronger cytotoxic effect of the combined treatment (Figure 2 D and Supplementary Figure 3). RNA-seq profiling indicated that the combined impairment of splicing and epitranscriptome had a stronger impact on RNA splicing than single treatments. In fact, comparing PladB to the combined treatment revealed a higher number of genes showing an intronic signal with greater inter-replicate variability (Supplementary Figure 4), a marked decrease in the Intron Jaccard Index (Wilcoxon test P < 2.4e-98 for both replicates - Figure 2E), and 1,200 isoform switches depleted in alternative 3’ and 5’ splice sites and enriched in alternative transcription start and termination sites (Figure 2F and Supplementary Figure 5). Together, these results indicate that m6A loss exacerbates cellular sensitivity to spliceosomal disruption, thereby compounding RNA splicing dysregulation and enhancing cytotoxicity

**Figure 2.**
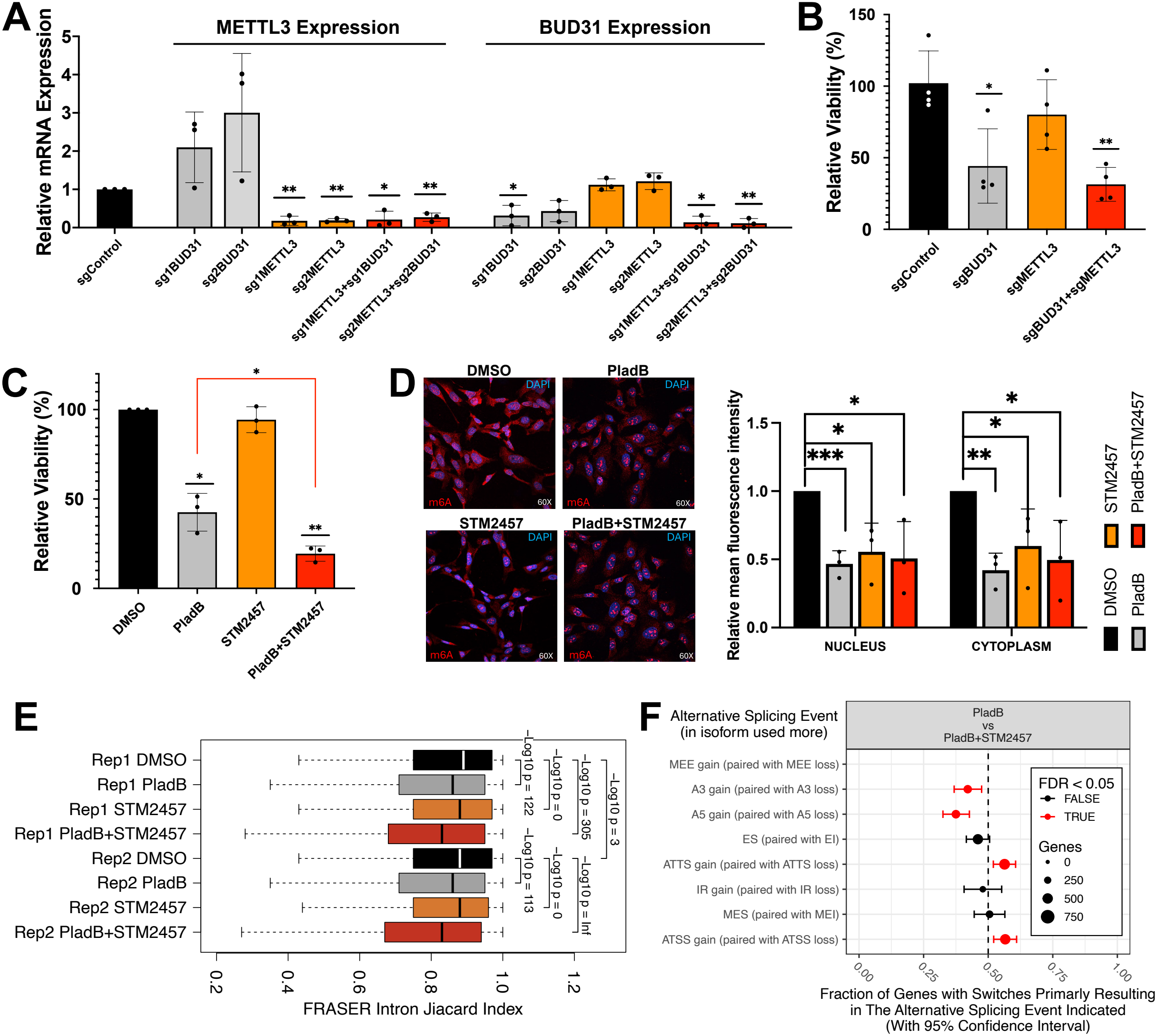
Cellular and transcriptional consequences of combined perturbation of splicing and m6A RNA methylation. (A) Relative METTL3 and BUD31 mRNA expression in sgControl cells and cells expressing single or combined sgRNAs targeting BUD31 (sg1BUD31, sg2BUD31) and METTL3 (sg1METTL3, sg2METTL3). Expression was quantified relative to the sgControl condition, which was set to 1. Data represent three biological replicates, error bars indicate one standard deviation, and asterisks indicate statistical significance (∗p<0.05,∗∗p<0.01) determined by a Student’s t-test against the sgControl condition. (B) Relative cell viability of sgControl, sgBUD31, sgMETTL3, and sgBUD31+sgMETTL3 cells. Viability was assessed via SRB luminescence after 72 h of doxycycline treatment and normalized to the sgControl condition. Data represent four biological replicates, error bars indicate one standard deviation, and asterisks indicate statistical significance (∗p<0.05,∗∗p<0.01) determined by a Student’s t-test against the sgControl condition. (C) Relative cell viability of cells treated with vehicle control (DMSO), Pladienolide B (PladB), STM2457, or combined PladB+STM2457. Viability was assessed via SRB luminescence after 72 h of treatment and normalized to the DMSO treated condition. Data represent three biological replicates, error bars indicate one standard deviation, and asterisks indicate statistical significance (∗p<0.05,∗∗p<0.01) determined by a Student’s t-test against the DMSO treated condition or between PladB and PladB+STM2457 (red bracket). (D) Representative immunofluorescence images (left) of m6A staining in cells treated with DMSO control, PladB, STM2457, or the combination of PladB and STM2457. m6A signal is shown in red and nuclei are counterstained with DAPI (blue). Images were acquired at 60× magnification. Quantification of mean m6A immunofluorescence intensity separately in the nuclear and cytoplasmic compartments, expressed relative to DMSO-treated cells (right). Data represent three independent biological replicates, with 10 independent fields of view acquired and pooled per replicate to calculate the mean value. Error bars indicate one standard deviation across the three independent replicates, and asterisks indicate statistical significance (∗p<0.05, ∗∗p<0.01, ∗∗∗p<0.001) determined by a Student’s t-test against the DMSO-treated condition. (E) Box plots of the FRASER intron Jaccard index across two biological replicates (Rep1 and Rep2) comparing DMSO, PladB, STM2457, and PladB+STM2457 treated cells. Center lines indicate medians, box limits indicate interquartile ranges (IQR), and whiskers extend to the most extreme data points within 1.5×IQR. The −log10 Wilcoxon test p-values for selected comparisons are reported. (F) Fraction of genes with isoform switches primarily resulting in the indicated alternative splicing event in PladB versus PladB+STM2457 treated cells. Dots indicate the fraction of genes, horizontal error bars represent 95% confidence intervals, dot size corresponds to the number of genes, and red coloring denotes statistical significance (FDR < 0.05).

### Combined inhibition of METTL3 and SF3B1 triggers innate immune activation through enhanced dsRNA accumulation

Given the known association between splicing and m6A deposition with the formation of dsRNA and transcripts linearization, respectively, we set out to investigate how the individual or combined perturbation of these processes impact dsRNA formation. Using immunofluorescence with the J2 antibody, we observed that both METTL3 or BUD31 depletion alone, as well as STM2457 or PladB treatment individually, led to significant accumulation of dsRNA within SUM159 cells (P < 0.05). Interestingly, dsRNA accumulation was further increased by both genetic and pharmacological combined treatments (Figure 3A,B). This increase was associated with the robust activation of innate immune response pathways, as shown by the upregulation at the RNA level of interferon-stimulated and NF-κB–responsive genes (Supplementary Figure 6), and enhanced secretion of IL-6 and IL-1β (Figure 3C). Together, these results indicate that m6A loss exacerbates spliceosome-induced dsRNA accumulation, thereby potentiating antiviral-like innate immune responses.

**Figure 3.**
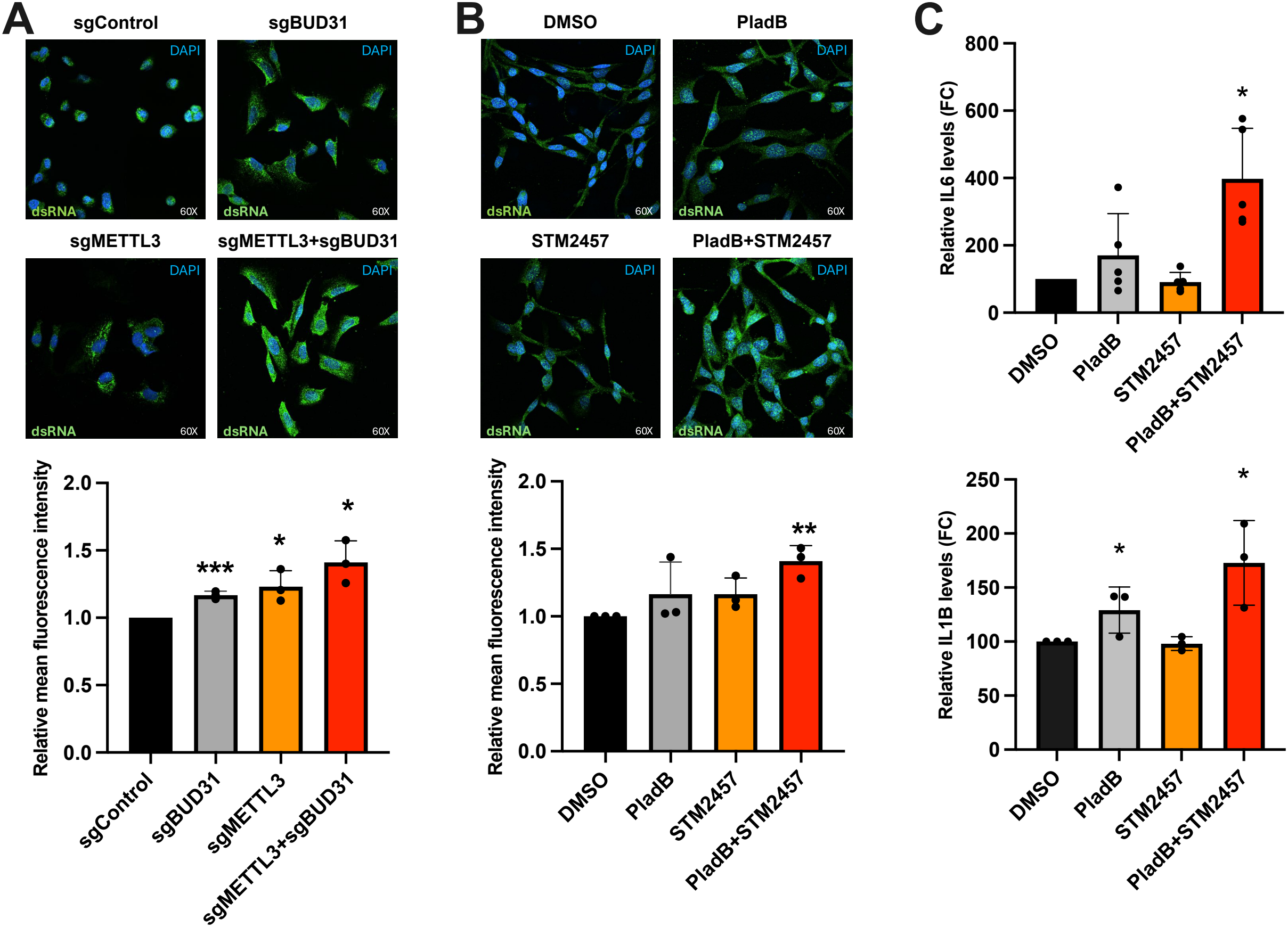
Double-stranded RNA accumulation and inflammatory cytokine secretion following combined perturbation of splicing and m6A RNA methylation. (A) Representative immunofluorescence images (top) of double-stranded RNA (dsRNA) in sgControl, sgBUD31, sgMETTL3, and combined sgMETTL3+sgBUD31 cells. The dsRNA signal is shown in green and nuclei are counterstained with DAPI (blue); images were acquired at 60× magnification. Quantification of relative mean dsRNA fluorescence intensity normalized to sgControl cells (bottom). Data represent three independent biological replicates, with 10 independent fields of view acquired and pooled per replicate to calculate the mean value. Error bars indicate one standard deviation across the three independent replicates, and asterisks indicate statistical significance (∗p<0.05, ∗∗∗p<0.001) determined by a Student’s t-test against the sgControl condition. (B) Representative immunofluorescence images (top) of dsRNA in cells treated with DMSO, Pladienolide B (PladB), STM2457, or combined PladB+STM2457. The dsRNA signal is shown in green and nuclei are counterstained with DAPI (blue); images were acquired at 60× magnification. Quantification of mean dsRNA fluorescence intensity relative to DMSO-treated cells (bottom). Data represent three independent biological replicates, with 10 independent fields of view acquired and pooled per replicate to calculate the mean value. Error bars indicate one standard deviation across the three independent replicates, and asterisks indicate statistical significance (∗∗p<0.01) determined by a Student’s t-test against the DMSO treated condition. (C) ELISA quantification of relative IL-6 levels in cells treated with DMSO, PladB, STM2457, or combined PladB+STM2457 for 72 h, normalized to the DMSO-treated condition; 5 biological replicates (top). ELISA quantification of relative IL-1β levels under the same treatment conditions, normalized to the DMSO-treated condition; 3 biological replicates (bottom). Error bars indicate one standard deviation, and asterisks indicate statistical significance (∗p<0.05) determined by a Student’s t-test against the DMSO-treated condition.

### Combined inhibition of METTL3 and SF3B1 drives MYC-dependent cytostasis and senescence

We next investigated the long-term cellular consequences of the combined perturbation. RNA-seq transcriptional profiling revealed that the combined impairment of METTL3 and SF3B1 leads to a marked reduction of MYC expression, in contrast to the modest effects observed with the perturbation of either factor alone (Figure 4A). Western blot showed the same scenario at protein level (94% with STM2475, 80% with PladB and 28% with PladB+STM2575) and Inmunofluorescence confirmed the same scenario (Figure 4B and Supplementary Figure 7). Notably, MYC downregulation was already evident as early as 24 h after treatment and became more pronounced at 72 h, underscoring the rapid and sustained impact of the combined inhibition (Supplementary figure 8). Interestingly, genome-wide m6A profiling with m6A-seq2 did not reveal appreciable changes in the m6A-epitranscriptome of MYC transcripts, as m6A peaks were consistently detected on MYC 3’UTRs across all experimental conditions (Figure 4C). This finding suggests that MYC expression regulation is not a direct consequence of its altered methylation following METTL3 inhibition. Given that SUM159 cells are highly MYC-dependent, this prompted us to examine cell fate more closely. Using real-time cell growth monitoring with CellCyte, we observed that STM2457 alone had no significant effect on proliferation and PladB only transiently slowed down growth before cells eventually resumed dividing. Rather, combined METTL3 and SF3B1 impairment imposed an immediate and persistent cytostatic effect (Figure 4D). Strikingly, this cytostatic phenotype was accompanied by morphological changes consistent with senescence, including an increase in nuclear size that was particularly evident in the combination-treated cells (Figure 4E) (Supplementary Figure 9). A senescence assay subsequently confirmed that the double treatment robustly induced senescence, far more than either treatment alone (Figure 4F).

**Figure 4.**
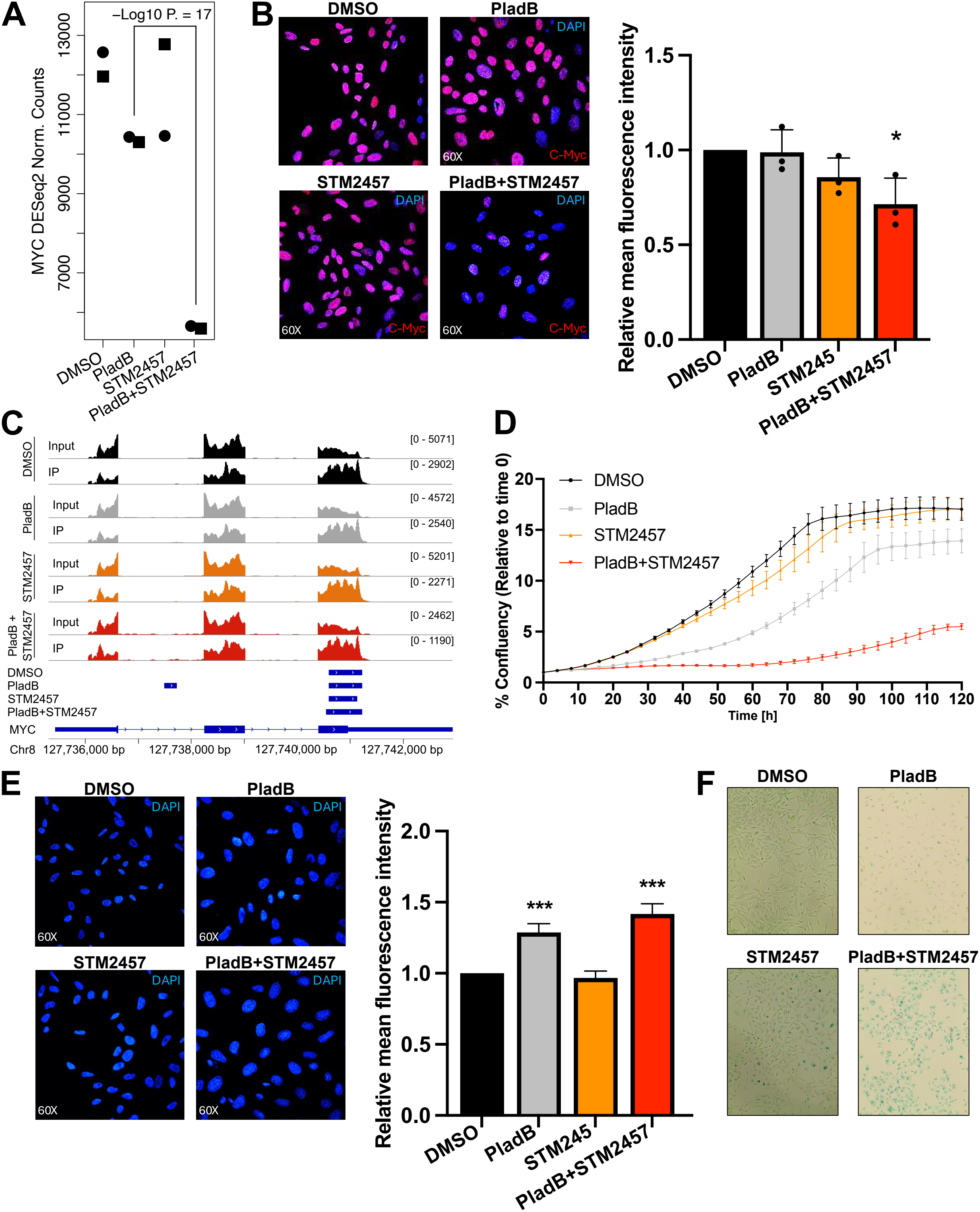
MYC downregulation, proliferation arrest, and senescence-associated phenotypes following combined perturbation of splicing and m6A RNA methylation. (A) DESeq2-normalized MYC transcript counts in cells treated with DMSO, Pladienolide B (PladB), STM2457, or combined PladB+STM2457 across two biological replicates (circles and squares). The DESeq2 -log10 adjusted p-value is reported. (B) Representative immunofluorescence images (left) of c-Myc (red) and DAPI (blue) staining in cells treated with DMSO, PladB, STM2457, or PladB+STM2457 for 72h (60× magnification). Quantification of relative mean nuclear c-Myc fluorescence intensity normalized to DMSO treated cells (right). Data represent three independent biological replicates, with 10 independent fields of view acquired and pooled per replicate to calculate the mean value. Error bars indicate one standard deviation across the three independent replicates, and the asterisk indicates statistical significance (∗p<0.05) determined by a Student’s t-test against the DMSO treated condition. (C) Genome browser tracks at the MYC locus showing input and m6A-IP read coverage alongside called m6A peaks (horizontal bars) across DMSO, PladB, STM2457, and PladB+STM2457 treated cells. (D) Cell proliferation curves measuring percent confluency (normalized to time 0) over 120 h using the CellCyte live-cell imaging system in cells treated with DMSO, PladB, STM2457, or PladB+STM2457. Data points represent the mean across three biological replicates, and error bars indicate one standard deviation. (E) Representative fluorescence images of DAPI-stained nuclei after 72 h of treatment with DMSO, PladB, STM2457, or PladB+STM2457 (60× magnification). Quantification of nuclear area obtained by immunofluorescence, normalized to the DMSO-treated condition (right). Data represent three independent biological replicates, with 10 independent fields of view acquired and pooled per replicate to calculate the mean value. Error bars indicate one standard deviation across the three independent replicates, and asterisks indicate statistical significance (∗∗∗p<0.001) determined by a Student’s t-test against the DMSO treated condition. (F) β-Galactosidase assay showing representative bright-field images of cells after 72 h of treatment with DMSO, PladB, STM2457, or combined PladB+STM2457.

### Combined inhibition of METTL3 and SF3B1 drive broad transcriptional modulation

To further characterize the molecular mechanisms underlying the combined perturbation of splicing and the m6A writing machinery, we used m6A-seq2 to jointly profile transcriptional programs and m6A patterning. m6A-seq2 allows jointly profiling total and m6A+ mRNA, the latter obtained through a unique competitive IP of barcoded mRNAs collected by pooling mRNA from all considered conditions, thus facilitating comparative analysis for both the transcriptome and the m6A-epitranscriptome^17^. First, we performed principal component analysis (PCA) on gene-level transcripts counts to assess replicate similarity and the global transcriptional impact of the treatments. The analysis revealed marked segregation among conditions, with the double treatment being the most distant from the control, suggesting a greater-than-additive response compared to single treatments (Figure 5A). This was confirmed by the number of differentially expressed genes (DEGs - DESeq2 adjusted p-value ≤0.05, absolute shrunken log2 fold change ≥ 0.5). The double treatment yielded 3,474 DEGs compared to the control, split evenly between up- and down-regulated genes (Figure 5B). Comparing the double treatment to the PladB treatment identified 1,099 DEGs, 64% of which were down-regulated (Figure 5B) and enriched for transcripts that were m6A-depleted upon METTL3 inhibition (Fisher’s exact test P = 1.4e−13, odds ratio = 2.4). These genes are of particular interest, as they may help define the specific molecular consequences of the combined SF3B1 and METTL3 impairment. Specifically, we focused on genes encoding transcripts that were lacking m6A in the control, and that were m6A+ upon SF3B1 inhibition but not following the combined treatment. Our goal was identifying m6A-dependent adaptive mechanisms that SUM159 cells could activate to cope with splicing impairment, which could not be triggered when the m6A epitranscriptome were simultaneously disrupted. This set comprises 58 genes (Figure 5C). Of these, 47 are not methylated upon METTL3 inhibition, whereas the remaining 11 are. Furthermore, 13 of the 58 genes are upregulated in the combined treatment relative to PladB treatment alone, while the remaining 45 are downregulated.

**Figure 5.**
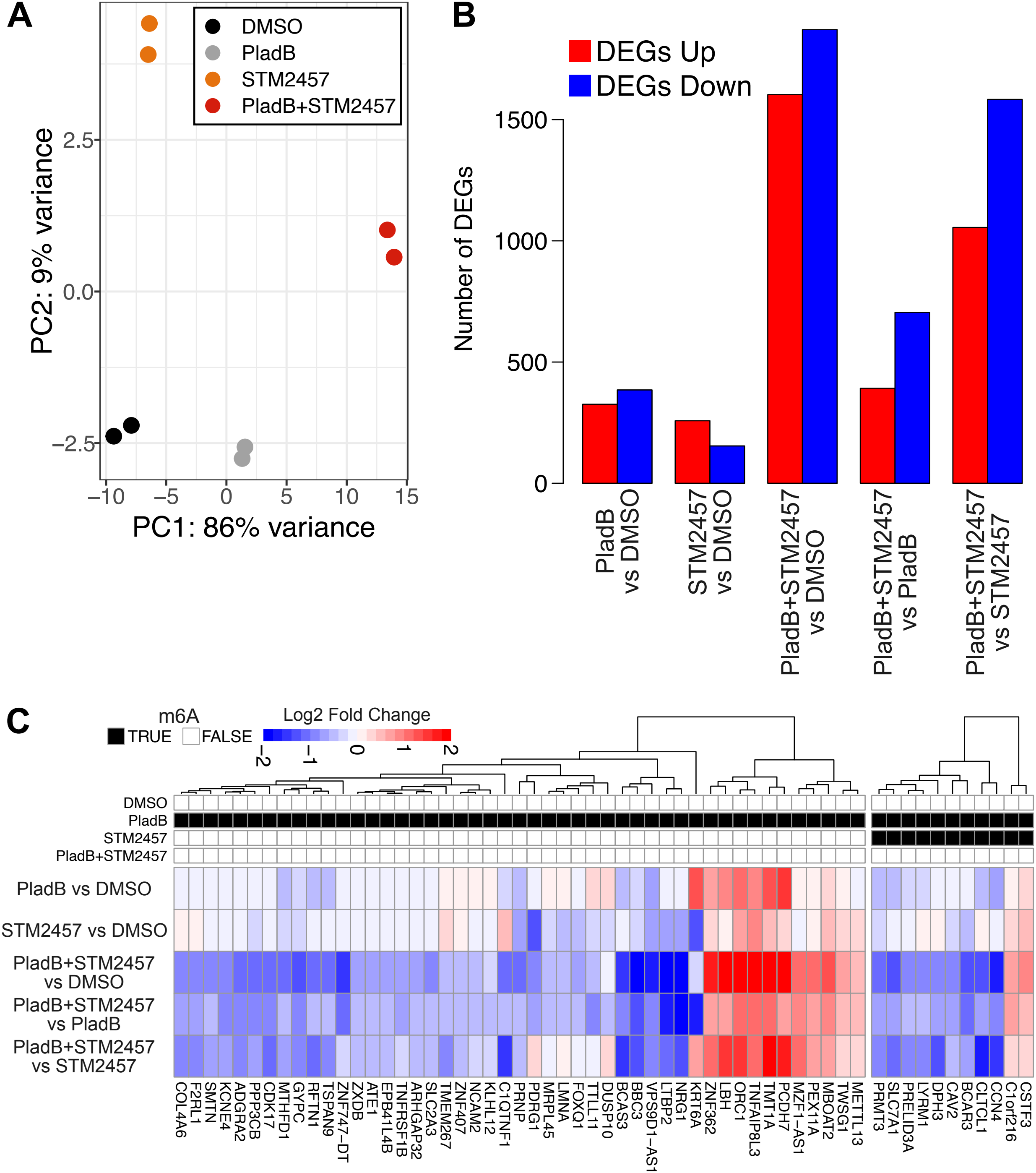
Transcriptional and epitranscriptional responses following combined perturbation of splicing and m6A RNA methylation. (A) Principal component analysis (PCA) of RNA-seq profiles from cells after 72 h of treatment with DMSO, Pladienolide B (PladB), STM2457, or combined PladB+STM2457 across two biological replicates. (B) Number of upregulated (DEGs Up, red) and downregulated (DEGs Down, blue) differentially expressed genes across the indicated pairwise treatment comparisons (DESeq2 adjusted p-value ≤0.05, absolute shrunken log2 fold change ≥ 0.5). (C) Hierarchically clustered heatmap showing shrunken log2 fold changes in expression across the indicated pairwise treatment comparisons for selected genes, annotated at the top for the presence (TRUE, black) or absence (FALSE, white) of m6A modification across DMSO, PladB, STM2457, and PladB+STM2457 conditions.

Notably, several of the modulated genes are directly involved in MYC regulation, oncogenic signaling, and senescence entry. Specifically a number of factors are markedly downregulated following the combined SF3B1 and METTL3 impairment. Among these, NRG1 promotes TNBC metastasis by sustaining c-Myc stability while limiting its recruitment to the promoter of the Fra-1 transcription factor via ERK signaling^18^. CNN4 (WISP1), a secreted cysteine-rich matricellular protein that is upregulated and involved in breast cancer tumorigenesis^19^, is an additional factor whose depletion reduces ERK signaling and c-Myc expression^20^. This depletion of TNBC-relevant signaling is further compounded by the loss of post-translational MYC regulators - most notably PRMT3, an arginine methyltransferase involved in breast cancer progression whose knockdown destabilizes c-Myc protein^21,22^, and the calcineurin subunit PPP3CB^23^. Furthermore, among the upregulated genes, MZF1-AS1 is closely tied to its sense transcription factor partner MZF1^24^, pointing to either a dysregulation of the MZF1/MYC axis or, on the contrary, p53 activation in breast cancer patients with wild-type p53^25^. Altogether, this multi-layered collapse of TNBC growth signals and MYC-stabilizing enzymes provides a mechanistic bridge linking combined splicing and m6A inhibition to MYC loss and senescent arrest.

## Discussion

Taken together, our findings support a model in which combined impairment of METTL3 and SF3B1 exposes two critical vulnerabilities of MYC-dependent breast cancer cells. On one hand, loss of m6A enhances the accumulation of aberrant dsRNAs generated upon spliceosome disruption, leading to activation of antiviral-like innate immune pathways and secretion of pro-inflammatory cytokines. On the other hand, the combined perturbation markedly reduces MYC expression, deregulating the transcriptional program that sustains proliferation in SUM159 cells. This dual stress response - dsRNA-driven innate immune activation and MYC-dependent proliferative shutdown - ultimately forces cells into a senescent state, explaining the synthetic lethality observed with the double treatment. Our study reveals that perturbation of the m6A machinery partially rewires the response of MYC-driven breast cancer cells to spliceosome inhibition. By integrating genetic and pharmacological approaches, we demonstrate that impairment of METTL3, in combination with impairment of the SF3B1 subunit of the spliceosome, leads to a synthetic lethal phenotype characterized by dsRNA accumulation, innate immune activation, MYC suppression, and cellular senescence. These results highlight the interplay between RNA modifications, splicing, and oncogenic addiction, establishing a mechanistic framework for the therapeutic exploitation of spliceosomal vulnerability in MYC-dependent cancers.

Previous work has established that MYC hyperactivation imposes a heavy burden on RNA processing, rendering cells particularly sensitive to splicing perturbation^4^. Consistently, impairment of spliceosome components such as SF3B1 or BUD31 compromises viability in contexts dependent by MYC over-activation. Our results extend this concept by showing that RNA modifications act as an additional layer modulating this vulnerability. Specifically, m6A depletion exacerbates the effects of spliceosome inhibition, enhancing accumulation of aberrant dsRNAs and triggering antiviral-like signaling. This is in line with reports that RNA modifications such as m6A or pseudouridylation can mask dsRNAs from detection by innate immune sensors, thereby suppressing interferon responses^14^. Our findings suggest that in the absence of m6A, dsRNA formed during spliceosomal stress becomes more readily recognized, amplifying innate immune activation and contributing to cell death.

In parallel, we observed that combined impairment of METTL3 and SF3B1 leads to a robust reduction in MYC expression at both transcript and protein levels. As SUM159 cells are highly MYC-addicted, this suppression derails their transcriptional program and halts proliferation. Real-time cell growth monitoring revealed a cytostatic effect unique to the double treatment, culminating in a senescence phenotype confirmed by dedicated assays. Taken together, these results suggest a dual mechanism of synthetic lethality: accumulation of immunogenic dsRNAs on one side, and deregulation of the MYC-driven transcriptional network on the other.

This dual vulnerability may provide important insights into the design of therapeutic strategies. Pharmacological splicing modulators such as Pladienolide derivatives or H3B-8800 have shown clinical potential, yet their efficacy is often limited by toxicity and context dependency^26,27^. Our data indicate that targeting RNA modifications, for instance with METTL3 inhibitors, may synergize with spliceosome-targeted therapies by simultaneously unleashing innate immune responses and suppressing oncogenic programs driven by MYC over-activation. This combinatorial approach may therefore broaden the therapeutic window and improve efficacy in triple-negative breast cancer and potentially in other MYC-amplified tumors.

Nevertheless, our study has limitations. First, we focused primarily on SUM159 cells, and future work should extend to additional MYC-dependent models to generalize these findings. Second, while we revealed the association between m6A loss, dsRNA accumulation, MYC downregulation, and senescence, yet the causal hierarchy between these processes remains to be dissected. For example, whether dsRNA-induced immune activation contributes directly to MYC suppression, or whether these are parallel outcomes of combined perturbation, requires further mechanistic investigation. Finally, *in vivo* validation would be important to assess whether the proposed combined impairment of splicing and m6A-writing epitranscriptome could be translated into a therapeutic benefit in the tumor microenvironment, where immune signaling plays a decisive role.

In summary, our results uncover a novel dimension of spliceosomal vulnerability, showing that m6A modifications modulate both innate immune responses and oncogene addiction in MYC-driven breast cancer. The combined inhibition of METTL3 and SF3B1 drives dsRNA accumulation, activates immune signaling, and destabilizes MYC expression, forcing cells into senescence. These findings establish a framework for therapeutic strategies that exploit the intersection between epitranscriptomics, RNA processing, and oncogenic transcriptional addiction.

## Materials and methods

### Cell culture

SUM159PT cells were routinely grown in Ham’s F12 (F-12 Nut Mix (1X) + GlutaMAX™ -I, Gibco®). Media was supplemented with 10% heat-inactivated FBS (south America origin), 5μg/mL Insulin, 1μg/mL Hydrocortisone, 10mM Hepes and 100μg/ml Hygromycin B. Cells were incubated at 37°C with 10% CO2.

### CRISPRi system

sgRNA generation for BUD31, METTL3, PUS7/7L and ADAR1 was performed using the Broad Institute tool - sequences are reported in Table 1. Plasmid LRG2.1 was digested with BSmBI restriction enzyme and incubated at 37°C overnight. The plasmid was isolated after the gel loading using the Gel Cleanup kit from Qiagen. sgRNAs were annealed using T4 PNK and incubated 30 minutes at 37°C and 5 minutes at 95°C and finally diluted 1:200 in water. For ligation of sgRNAs to the vector DNA, T7 ligase was used, and samples were incubated at 25°C for 30 minutes. For bacteria transformation we used STbl 3 colonies. Briefly, we swirled and incubated bacteria with 5 μl of plasmid suspension (50 ng) on ice for 30 or 5 minutes. Heat shock at 42°C for ∼1 minute and incubation on ice for 2 minutes followed. 90 μl of LB were added and the suspension was shaken at 225 rpm for 60 minutes at 37°C. We seeded bacteria in LB AGAR + Ampicillin plates and incubated the plates ON at 37°C. Once the colonies were grown, we took 1 colony per plate and incubated them during the day at 37 °C in LB + Ampi medium, 1:500 Ampi. A mini prep was used to extract DNA and the samples were sent to Sanger Sequencing to verify the insertion of the sgRNA of interest. Subsequently a maxi prep was performed using NucleoBond Xtra Maxi kit to extract the sgRNA plasmids. Generation of stable SUM159 cell line expressing dCas9-KRAB the sgRNA of interest was performed as follows. HEK293T cells were seeded in 10-cm dishes and cultured until they reached 80% confluency. Then, the cells were transfected with plasmid LRG2.1, psPAX2 packaging plasmid, and pMD2.G envelope plasmid using lipofectamine 3000 transfection reagent. After 24 and 48 hours, the lentivirus-containing supernatant was collected and filtered through a 0.45-µm filter. For SUM159PT cell transduction, SUM159 cells were seeded in 6-well plates and transduced with the collected lentivirus in the presence of 8 µg/mL polybrene. After 48 hours, the medium was replaced with fresh medium containing 2 µg/mL puromycin for selection. Stable cell lines expressing dCas9-KRAB sgRNA were generated by puromycin selection.

**Table 1.**
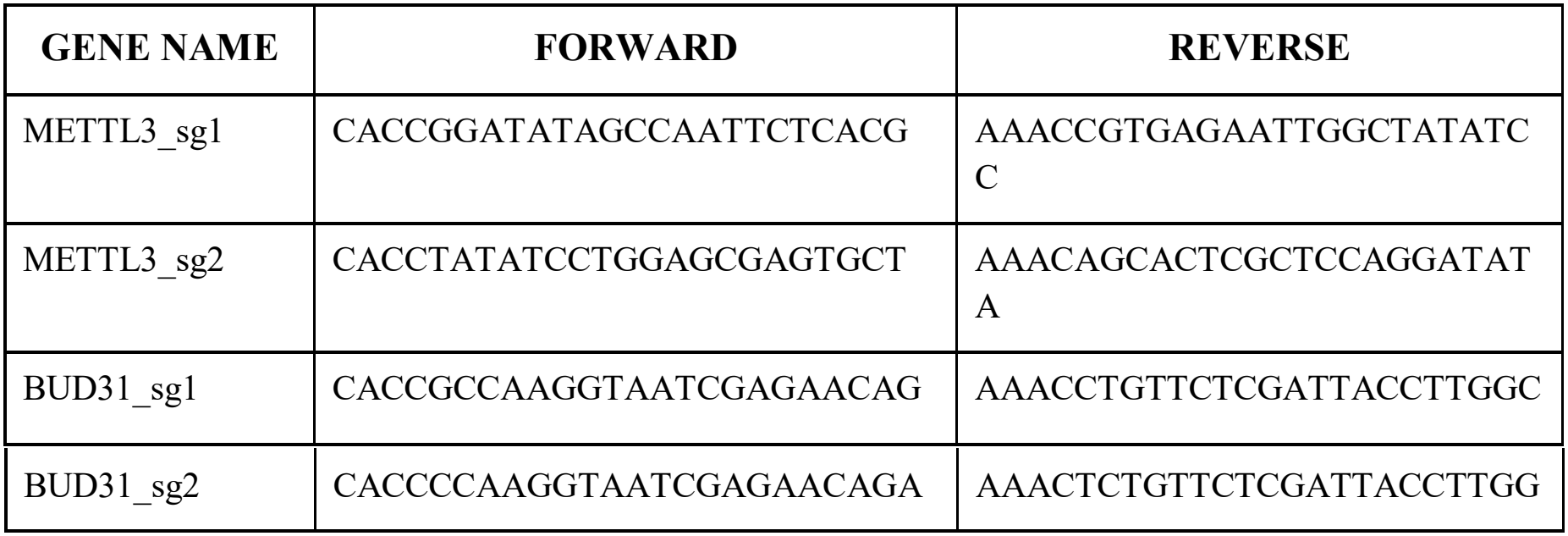
Sequences of single-guide RNAs (sgRNAs). Forward and reverse oligonucleotide sequences used for the generation of CRISPR/Cas9 sgRNAs targeting *METTL3* and *BUD31*. Two independent sgRNAs were designed for each gene. All sequences are presented in the 5′–3′ orientation and include the overhangs required for cloning into the sgRNA expression vector.

### RNA isolation and Retrotranscription

Total RNA was isolated from SUM159PT cells using the Trizol™ reagent. Cells were lysed by adding 1 ml of Trizol reagent to a 10 cm diameter dish. Samples in Trizol were left at room temperature for 5 min to allow complete dissociation of the nucleoprotein complex. For 1 ml of Trizol, 200μl of chloroform were added. Samples were centrifuged at 12,000x g for 15 min at 4 °C and the upper aqueous phase was transferred to a clean eppendorf tube. For 1 ml of Trizol reagent, 500μl of isopropyl alcohol were added and centrifugation at 12,000x g for 30 min at 4 °C followed. After supernatant removal, RNA pellets were washed with 1ml of cold 75% ethanol. Samples were mixed by vortexing and centrifuged at 7,500x g for 5 min at 4 °C. Ethanol was discarded and pellets were left to air-dry. Finally, RNA pellets were dissolved in RNase-free water. First strand cDNA synthesis was performed on total RNA (1μg). Retro Transcription reaction was prepared by adding 50μM Random primers, 10mM dNTPs and Superscript III (Invitrogen). Samples were heated at 65 °C for 5 min and chilled on ice for 2 min. To each sample, a mix of 5x First Strand Buffer, 0.1 M DTT, 20 U/μl RNAse inhibitor and 200 U/μl SSIII was added, and samples were incubated following the SuperScript™ III VILO™ reverse transcriptase protocol.

### Quantitative Real Time PCR (qRT-PCR)

qRT-PCR analysis was performed using the SYBR-green from Biorad. 10ng of cDNA were loaded. 10mM primers were used - see Table 2 for Primer sequences. GAPDH was used as a housekeeping gene for all the analysis.

**Table 2.**
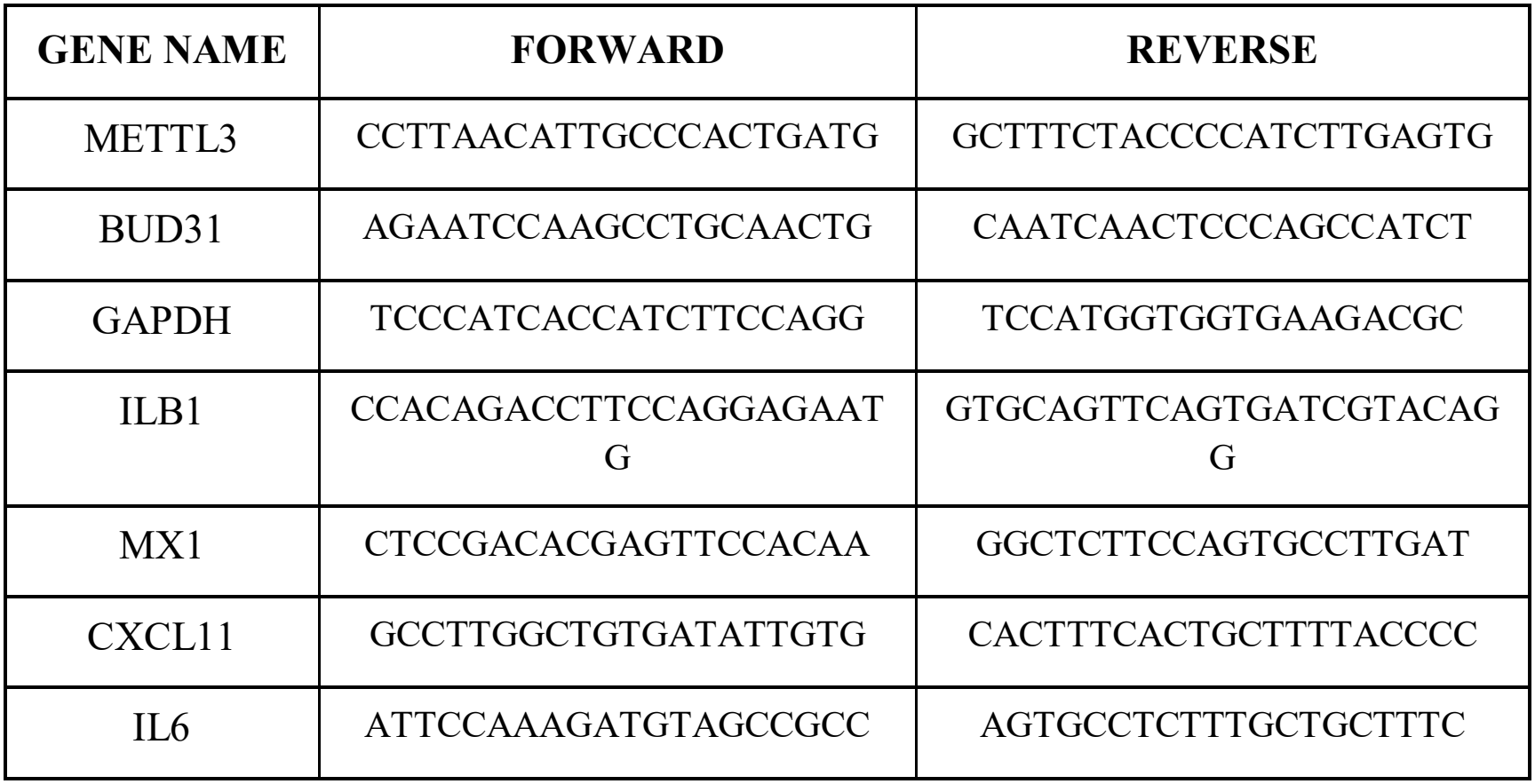
Primer sequences used for quantitative real-time PCR (RT-qPCR). Forward and reverse primer sequences used to assess the expression of *METTL3*, *BUD31*, *IL1B*, *MX1*, *CXCL11*, and *IL6* by RT-qPCR. *GAPDH* was included as a reference gene for normalization. All primer sequences are presented in the 5′–3′ orientation.

### Protein isolation and Western Blot (WB) analysis

Proteins were isolated from the organic phase obtained from the RNA extraction protocol with Trizol reagent. Phase was resuspended in 100% methanol and centrifuged at 4 °C, 13000 rpm for 10 min. After washing steps, samples were centrifuged, and supernatant was discarded. Pellets were resuspended in 1% SDS and quantified using Pierce^TM^ BCA Protein Assay Kit (Thermo Fisher). Titration curve was obtained using Kit BSA, 2 μg/ml and absorbance was read at 560 nm using quick read programme at GloMax® Explorer machine (Promega). Western blot analysis was performed using Criterion™ TGX Stain-Free™ Precast Gels, gradient 4-15% (Bio-Rad). Transfer step on a nitrocellulose membrane occurred by Trans-Blot^®^ Turbo^TM^ for Transfer System (Bio-Rad) in Transfer buffer. Incubation with primary antibody (1:1000 dilution in 5% non-fat milk in 1X TBS 1% Tween-20) and secondary antibody (1:10000 dilution in 5% non-fat milk in 1X TBS 1% Tween-20) followed. After washing steps, membrane was acquired at ChemiDoc XRS+ Imaging System from Bio-Rad by chemiluminescence reaction using 1:1 solution of Clarity Western ECL Substrate (Peroxide solution) and Clarity^TM^ Western ECL Substrate (Luminol/Enhanced solution). Antibodies used (METTL3, BUD31, PUS7/PUS7L, CAS9, MYC and ADAR1) were synthesized by Cell signaling.

### Sulforhodamine B Assay for cell viability analysis

SUM159 were seeded at 2000 cells/well in 6 replicates on a 96-well plate. Doxycycline was added to a final concentration of 1μl/ml (1000X) for 72h or 1 week depending on the experiment. After incubation at 37 °C, cells were fixed and stained following SRB colorimetric assay for cytotoxicity screening. Briefly, 100μl of cold Trichloroacetic acid (TCA) were added to each well and the plate was incubated for 1h at 4 °C. 4 washing steps with tap water followed and the plate was left to dry. Cells were dyed with Sulforhodamine B (SRB) by adding 100μl of 0.057% SRB solution to each well and they were incubated at RT. After 30 min incubation, cells were washed with 1% acetic acid and left to dry. For plate reading, 200μl of 10mM Tris base solution (pH 10.5) were added and SRB was left to fully dissolve on a shaker. Absorbance was read at the GloMax® Explorer machine (Promega) at 510 nm.

### Proliferation assessment by CellCyte live-cell imaging

SUM159 were seeded in 96-well plates at a density of *2000 cell x well* in complete Ham’s F-12 medium supplemented with 5% FBS, 5 µg/mL insulin, and 1 µg/mL hydrocortisone. After a 24 h attachment period, cell proliferation was monitored for 5 consecutive days using the CellCyteX live-cell imaging platform (CYTENA). The system performed automated bright-field imaging at predefined time intervals (every 4 h), under incubation conditions (37 °C, 10% CO_2_). Confluence values were calculated by the integrated CellCyte software, and growth curves were generated from the average confluence across replicate wells. Data were normalized to the initial confluence values to account for seeding variability.

### ELISA

The ELISA assay was performed by using the ELISA kit for the quantification of human IL-6 (E-EL-H6156-Elabscience) and human IL-1β (E-EL-H0149 Elabscience), following the manufacturer’s instructions. SUM159PT cells were allowed to grow in 10 cm diameter dishes using standard tissue culture procedures until cells reached near confluency and were treated in order to obtain the desired conditions. Supernatant was centrifuged at 1000×g at 4°C for 20 minutes and collected to carry out the assay. Cell lysates were obtained by washing cells with pre-cooled PBS and dissociating them with trypsin. Suspension was then collected into a centrifuge tube for 5 min at 1000xg. Medium was discarded and 3 washing steps with PBS followed. For each 1x10^6^ cells, 200 μL of pre-cooled PBS were added to keep the cells suspended and the freeze-thaw process was repeated several times in order to obtain fully lysed cells. Cell lysate was centrifuged for 10 min at 1500xg at 4°C. Cell fragments were removed and supernatant was collected to carry out the assay. 30 mL of concentrated Wash buffer were diluted with 720 mL of deionized or distilled water. Standard Solution was reconstituted with 1 mL of diluent, then serial dilutions were performed to create a standard curve. Just before use, the 100× concentrate of Biotinylated Antibody Solution and the 100× concentrate of HRP Conjugate Solution were diluted with diluent at a 1:99 ratio. The assay was performed by adding 100 μL of standard, sample, or blank to the appropriate wells of the ELISA plate. Incubation at 37°C for 90 minutes followed. 100 μL of biotinylated antibody for detection were added and incubated at 37°C for 1 hour. 3 washing steps with a wash buffer followed. 100 μL of HRP conjugate were added, the plate was incubated at 37°C for 30 minutes and then washed 5 times. 90 μL of substrate for color development were added and incubation at 37°C for 15 minutes in the dark followed.

50 μL of stop solution were added and the absorbance was read at 450 nm. Results were obtained by constructing a standard curve using the measured OD values. The concentration of the samples was determined by comparing the OD values to the standard curve and multiplying by the appropriate dilution factor.

### Dot Blot analysis

mRNA was isolated from total RNA using the μMACS^TM^ Isolation Kit following the manufacturer’s instructions and concentration was determined using Qubit^®^ RNA HS (High Sensitivity) Assay Kits. mRNa was denatured at 70 °C in a heat block for 5 min and immediately chilled on ice to prevent re-formation of secondary structures. 100 ng of mRNA for each condition were dropped onto the Hybond-N+ membrane optimized for nucleic acid transfer. Crosslinking of spotted mRNA to membrane was performed in a Stratalinker 2400 UV Crosslinker twice using the Auto Crosslink mode (1,200 microjoules; 50 sec) and membrane was washed in 10 ml of wash buffer (1X DPBS, 0.02% Tween-20) for 5 min at room temperature to remove the unbound mRNA. Membrane was first incubated in 10 ml of blocking buffer (5% non-fat milk in 1X DPBS 0.02% Tween-20) for 1 h at room temperature with gentle shaking and then incubated with the anti-m6A antibody (Cell signaling) diluted 1:1000 in 1X DPBS, 0.02% Tween-20, 5% non-fat milk) overnight at 4 °C with gentle shaking. After the O/N antibody incubation the membrane was washed three times for 5 min in 1X DPBS-Tween. After that, it was incubated with anti-mouse IgG-HRP diluted 1:5000 dilution in 10 ml of 1X DPBS, 0.02% Tween-20 for 1h at room temperature. Following other three washes in 10 ml of 1X DPBS-Tween, membrane was incubated with 5 ml of ECL Western Blotting Substrate for 5 min in darkness at room temperature and exposed at the ChemiDoc XRS+ Imaging System from Bio-Rad to develop the film. For the control loading, the membrane was left to air dry, incubated with 1X MethyleneBlue for 5 minutes and finally exposed at ChemiDoc XRS+ Imaging System.

### Immunofluorescence

SUM159 cells were seeded on 13 mm sterile round coverslips overnight at 37°C to get 60-70% confluent cells. Following respective drug treatments, cells on coverslips were washed three times with PBS then fixed using Methanol/Acetone 1:1 for 5 min at room temperature. Coverslips were washed three times with PBS then treated with blocking solution (BSA5%-PBS) for 1h at room temperature. Blocking solution was removed and coverslips were washed and incubated with primary antibody (Mouse anti-J2 (RNT-SCI-10010200, Jena Bioscience), 1:250) diluted in BSA 0,5% PBS for 1 h at room temperature. Following incubation, primary antibody solution was removed, and coverslips washed three times with BSA 0,5% PBS solution for 5 min each. Coverslips were then incubated with secondary antibody (Goat anti-Mouse IgG (H+L) Highly Cross-Abssorbed Secondary Antibody, Alexa Fluor™ Plus 488 (A-11034, Invitrogen), 1:500) diluted in BSA 0,5% PBS for 1 h at room temperature. Following incubation, secondary antibody solution was removed, and coverslips washed three times with PBS for 5 min each. Coverslips were incubated in 3% paraformaldehyde (Thermo Scientific) and washed three times with PBS. Coverslips were incubated in DAPI solution (diluted 1:3000 in PBS) protected from light for 12 min at room temperature. DAPI solution was removed, then coverslips were washed twice with PBS and ddH2O and mounted upside down on a drop of Mowiol on a clean glass slide. Coverslips were left overnight, protected from light at room temperature to dry. Once dry, glass slides were stored at 4°C, protected from light until imaging. Cells were detected and imaged by a Nikon T2 Series microscope. Antibody validation is provided on the manufacturer’s website.

Confocal fluorescent images were obtained by a Nikon T2 Series microscope, equipped with brightfield and fluorescence capabilities. Nikon Plan Fluor objectives lenses were used for a 60x magnification and a high-resolution digital camera compatible with the Nikon T2 Series was used for image capture. Glass slides with samples suitable for brightfield and fluorescence imaging were prepared and fluorescent Dyes (DAPI, FITC, TRITC) were chosen based on the sample type. Nikon Type N immersion oil was applied for high magnification (60x,100x) objectives. Nikon NIS-Elements imaging software was used for image acquisition, analysis, and processing.

### m6Aseq2 data analysis

Transcriptomic libraries, including both input RNA-seq and parallel m6A immunoprecipitation fractions, were generated as follows. Total RNA was extracted and poly(A)-enriched prior to fragmentation. Fragmented RNA was barcoded and subjected to immunoprecipitation using an anti-m6A antibody (Synaptic Systems, 202-111), while an aliquot of fragmented RNA was retained as an input control. Input and immunoprecipitated fractions were reverse-transcribed, adapter-ligated, PCR-amplified, and quality-controlled according to established procedures^17^. Paired-end libraries were sequenced on an Illumina NovaSeq 6000 platform. RNA-seq experiments were performed in biological triplicate, but one replicate was excluded from the analysis due to low throughput in two IP conditions. Upon FASTQ file demultiplexing (based on perfect matches between reads and sample barcodes - custom R script), reads were aligned to the hg38 genome with STAR using default parameters. Uniquely mapped reads were retained by filtering alignments based on mapping quality (samtools view -hb -q 255). Input BAMs were randomly subsampled to match the minimum throughput, while IP BAMs were randomly subsampled to preserve the input-to-IP read ratio for each sample (R script). m6A peaks were called using the R Bioconductor package TRESS^28^ with the following parameters: IncludeIntron TRUE, binsize 50, WhichThreshold fdr_lfc, pval.cutoff0 1e-5, fdr.cutoff0 0.05, lfc.cutoff0 0.7, lowcount 30. Upon profiling, m6A peaks were annotated by overlap with a unique transcriptional unit (Ensembl annotation 104; R script). Gene expression levels were quantified from Input samples based on the overlap of both R1 and R2 reads with a unique transcriptional unit (Ensembl annotation 104; R script). Intronic reads were defined as those overlapping one portion of the gene never annotated as an exon. DESeq2^29^ was used for differential gene expression analysis (default parameters; adjusted p-value <= 0.05, |log2 fold change| >= 0.5) and log2 fold change shrinkage. The R Bioconductor package IsoformSwitchAnalyzeR^30^ was used to investigate alternative splicing following the approach presented in the vignette and starting from Salmon^31^ quantifications (default parameters; R script). The R Bioconductor package FRASER^32^ was used to investigate global modulations in the Intron Jaccard Index following the approach presented in the vignette (default parameters; R script). Figures and statistical analyses not discussed above were generated in R.

## Data Availability Statement

The sequencing data will be openly available in SRA after publication.

## Acknowledgements

This work was supported by grants from the Italian Association for Cancer Research (AIRC) - project IG 2020 (ID. 24784) to M.P., the Giorgio Boglio fellowship from AIRC (ID. 26611) to M.F., and an AIRC fellowship (ID. 25399) to L.C.T. We would like to thank Francesco Nicassio (IIT), Achille Broggi (CIML) and Toma Tebaldi (CIBIO) for insightful discussions. In particular, we thank the Laboratories of Francesco Nicassio and Achille Broggi for sharing cell lines and reagents. We would like to acknowledge that the research activity herein was carried out using the IIT HPC infrastructure, and through the support of the IEO Genomic Unit and of Dr. Simona Rodighiero and Dr. Mattia Merenda of the IEO Imaging and Screening Unit.

## Author Contributions

LCT designed the experiments and performed the majority of the experiments; GG and AdP contributed to conducting the experiments; LCT, GG, AdP contributed analyzing the obtained experimental data; SM contributed analyzing the omics data; MF led the bioinformatic analyses; MF and MP conceived the study, supervised the experimental and computational work; LCT, MF and MP secured the necessary funding; LCT, MF and MP wrote the manuscript.

## Notes

### Competing Interest Statement

The authors have declared no competing interest.

