## Supplementary Figures for "m6A enhances spliceosomal vulnerability and innate immune activation in MYC-driven Triple Negative Breast Cancer"

Corresponding authors: Mattia Furlan, current affiliation Istituto Nazionale Oncologico Candiolo, mattia.furlan@inoc.it, X handle @MattiaFurlan8; Mattia Pelizzola, University of Milano-Bicocca, mattia.pelizzola@unimib.it, X handle @MattiaPelizzola


### Supplementary Figures

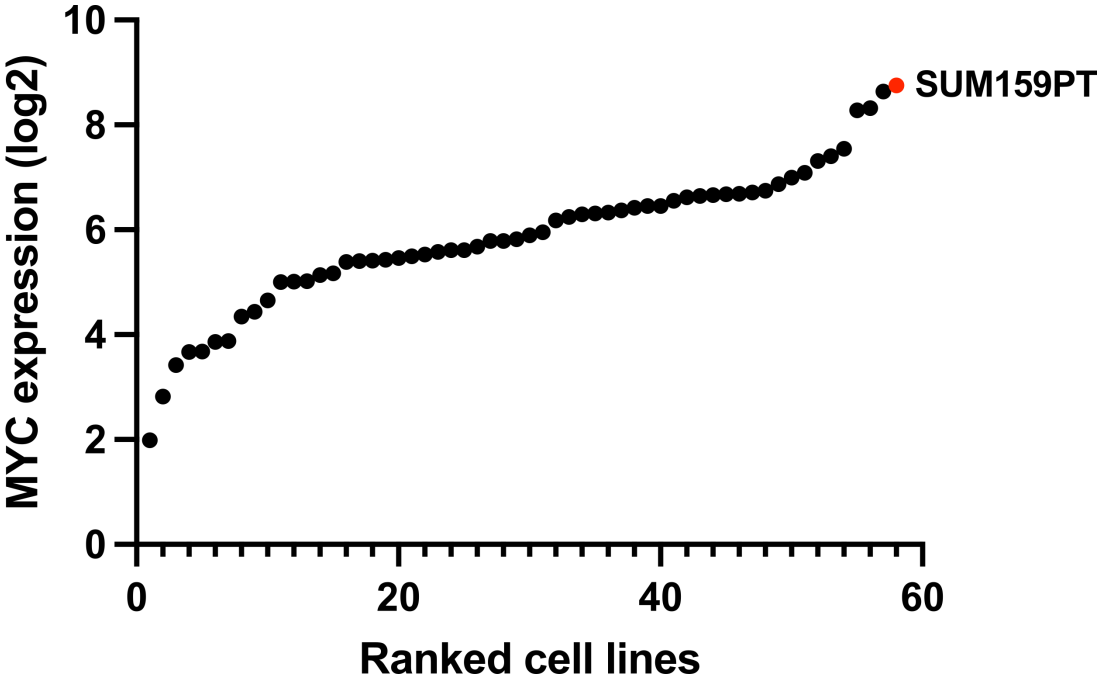


**Supplementary Figure 1: MYC expression levels across a panel of cancer cell lines.** Ranked plot of MYC expression across a panel of breast cancer cell lines in log2 scale. SUM159PT cells are highlighted in red.

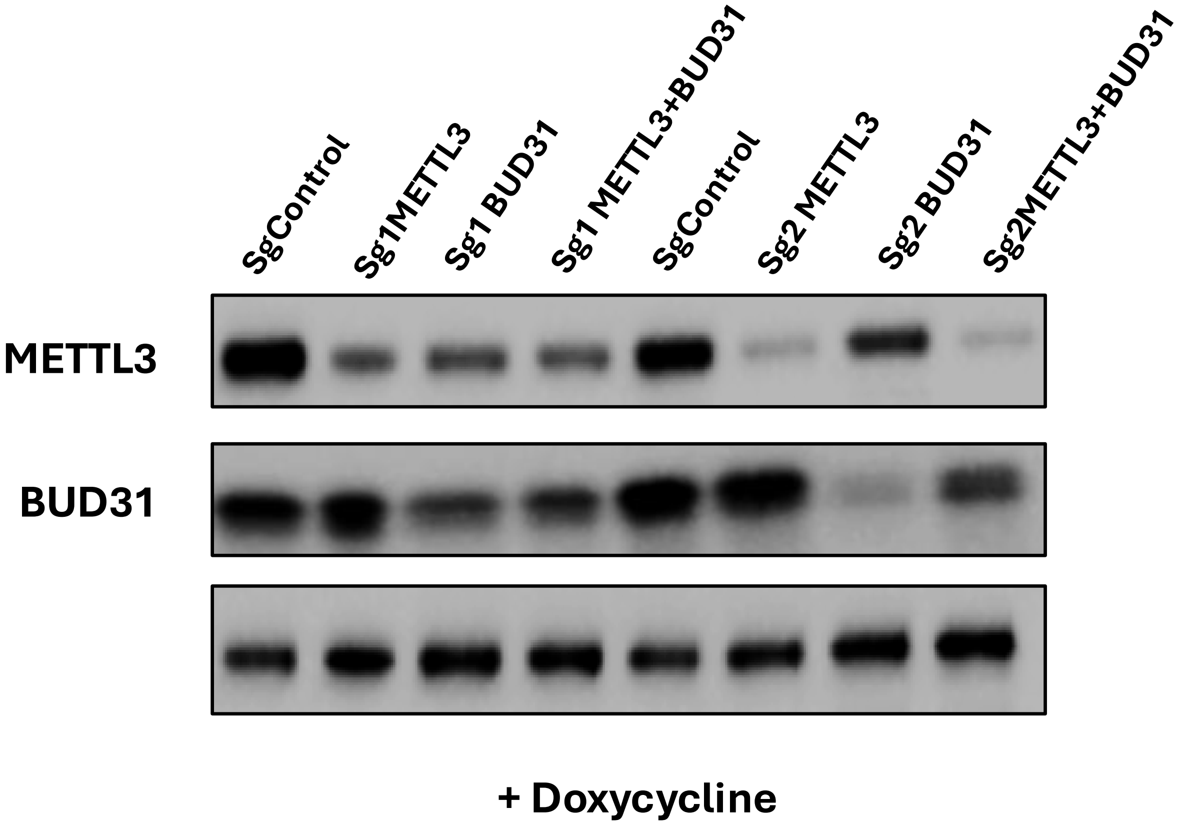


**Supplementary Figure 2: Validation of METTL3 and BUD31 depletion at the protein level.** Representative immunoblot analysis of METTL3 and BUD31 protein expression in cells expressing sgControl, sgMETTL3, sgBUD31, or combined sgMETTL3/sgBUD31 constructs. Two independent sgRNAs for each target are shown. Cells were harvest following 72h of doxycycline induction. The lower blot represents Vinculin control used for normalization.

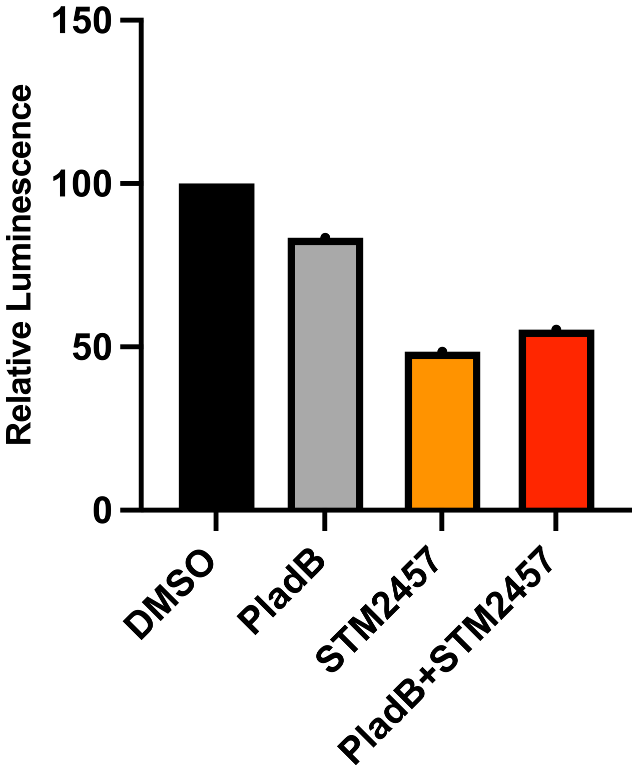


**Supplementary Figure 3: Global m6A abundance following pharmacological perturbation of splicing and m6A RNA methylation.** Assessment of global m6A abundance using an antibody-based ELISA assay. The bar plot shows relative luminescence following 72 h of treatment with DMSO (vehicle control), STM2457, PladB, or a combination of PladB and STM2457.

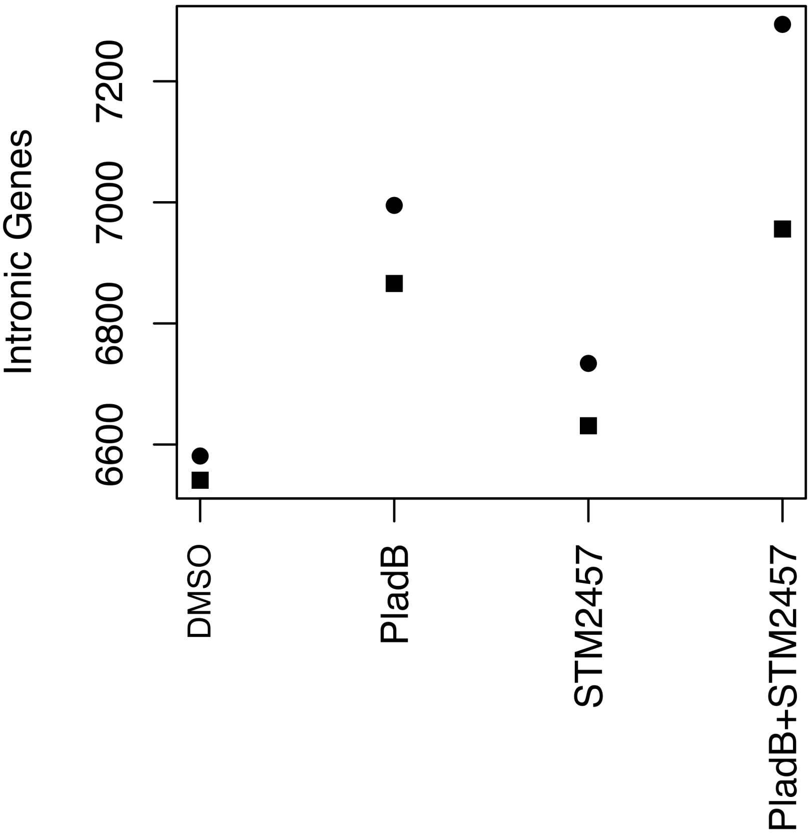


**Supplementary Figure 4: Genes with intronic signal following pharmacological perturbation of splicing and m6A RNA methylation.** Number of genes with intronic signal (at least 100 intronic reads) in cells treated with DMSO, Pladienolide B (PladB), STM2457, or a combination of PladB and STM2457 across two biological replicates (circles and squares).

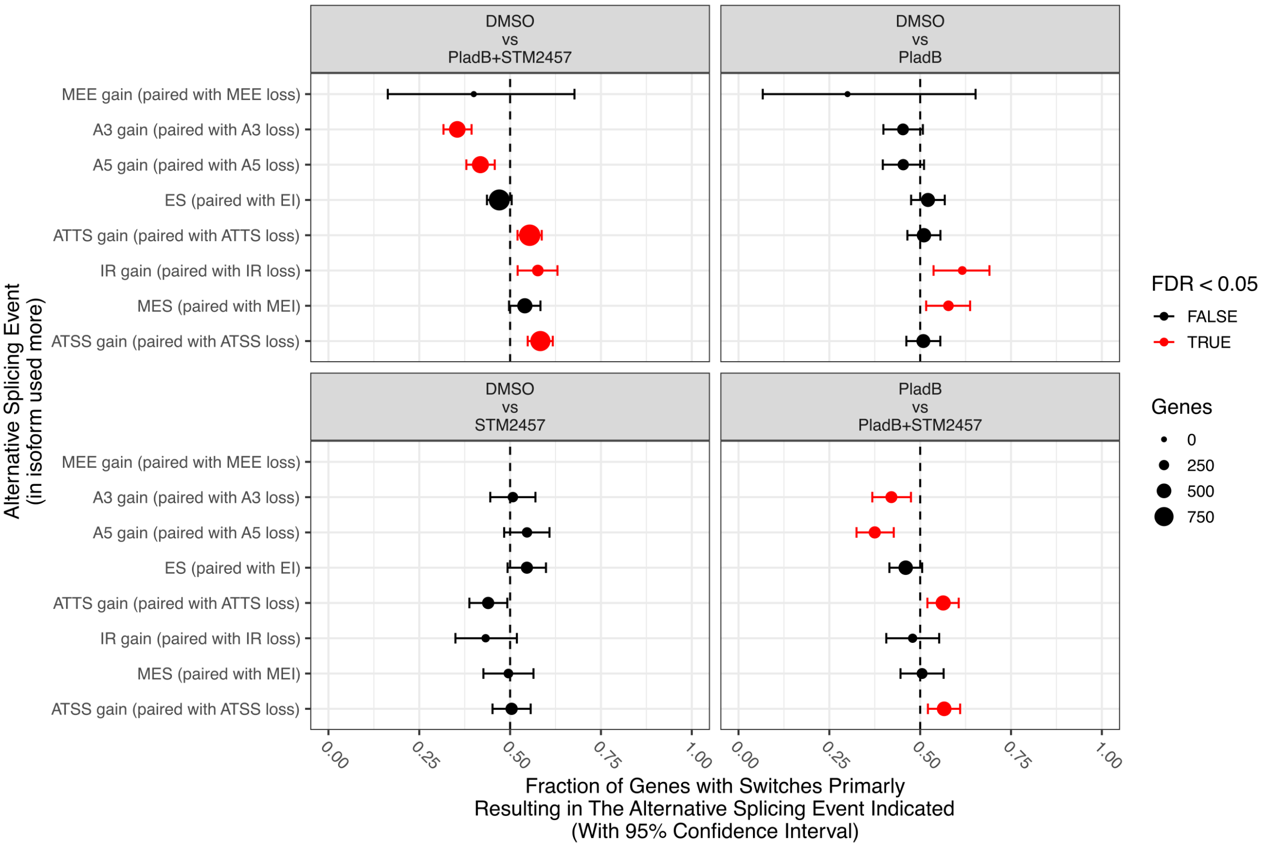


**Supplementary Figure 5: Splicing modulation following pharmacological perturbation of splicing and m6A RNA methylation.** Fraction of genes with isoform switches primarily resulting in the indicated alternative splicing event in PladB- versus DMSO-treated cells. Dots indicate the number of genes, horizontal error bars represent 95% confidence intervals, dot size corresponds to the number of genes, and red coloring denotes statistical significance (FDR < 0.05).

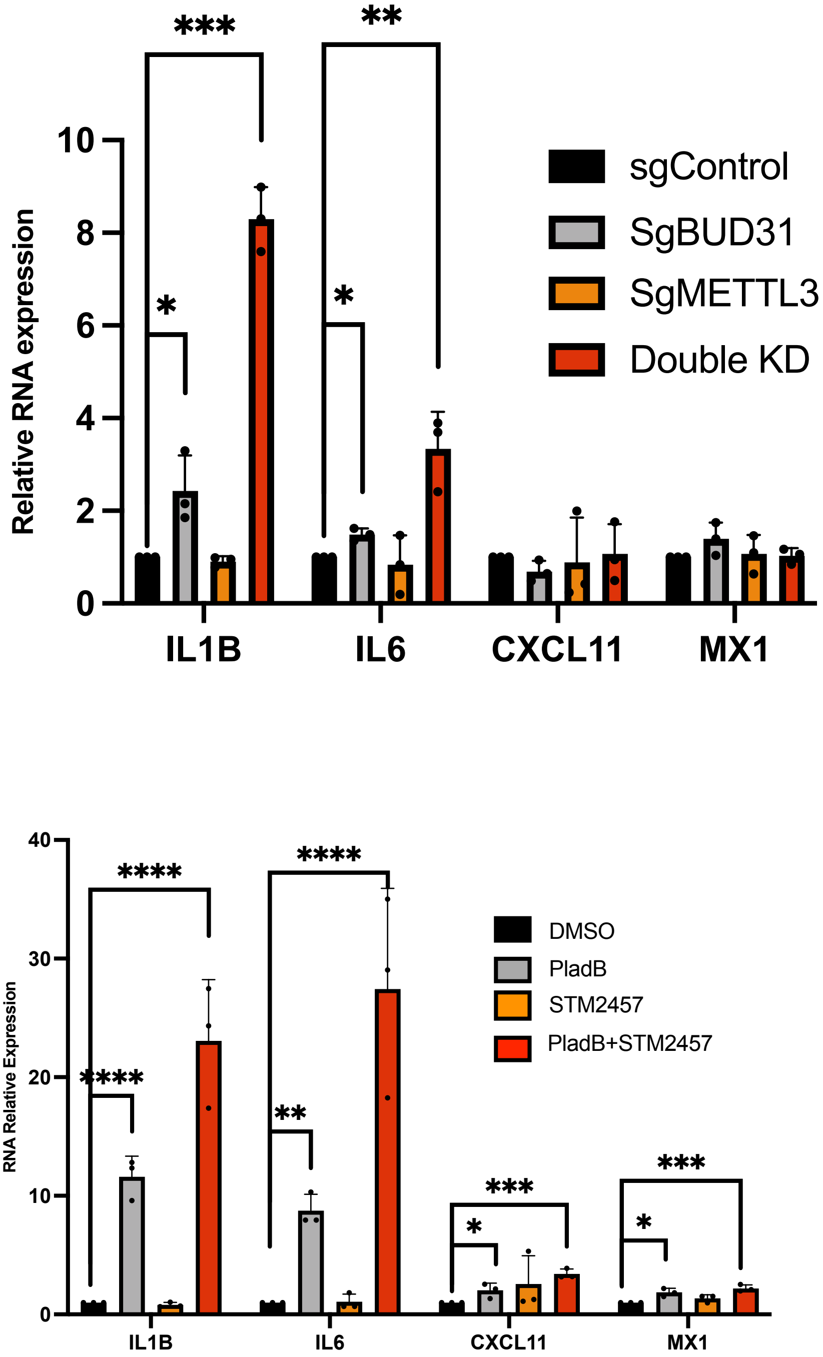


**Supplementary Figure 6: Combined disruption of METTL3 activity and splicing activates inflammatory and innate immune-response genes.** Relative mRNA expression of IL1B, IL6, CXCL11, and MX1 following genetic or pharmacological perturbation of METTL3 and the splicing machinery. Top, relative mRNA expression in sgControl, sgBUD31, sgMETTL3, and BUD31/METTL3 double-knockdown cells following 72 h of doxycycline induction. Bottom, relative mRNA expression of the same genes in cells treated with DMSO, PladB, STM2457, or a combination of PladB and STM2457. Data represent three independent biological replicates, with individual data points shown. Statistical significance was determined using Student’s t-test by comparing each indicated condition with its corresponding control (sgControl or DMSO). *$P < 0.05$, **$P < 0.01$, ***$P < 0.001$, ****$P < 0.0001$.

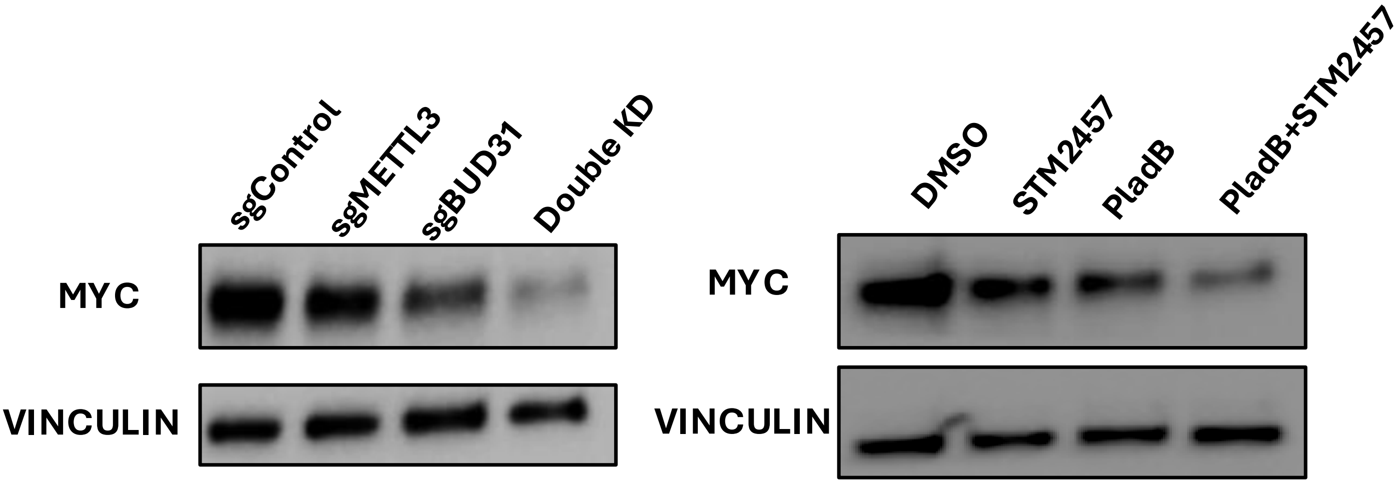


**Supplementary Figure 7: Combined perturbation of METTL3 and splicing reduces MYC protein abundance.** Representative immunoblots showing MYC protein levels following genetic or pharmacological perturbation of METTL3 and the splicing machinery in SUM159 cells. Left, MYC protein levels in sgControl, sgBUD31, sgMETTL3, and BUD31/METTL3 double-knockdown cells following 72 h of doxycycline induction. Right, MYC protein levels in SUM159 cells following 72 h of treatment with DMSO, STM2457, PladB, or a combination of PladB and STM2457. Vinculin was used as a loading control.

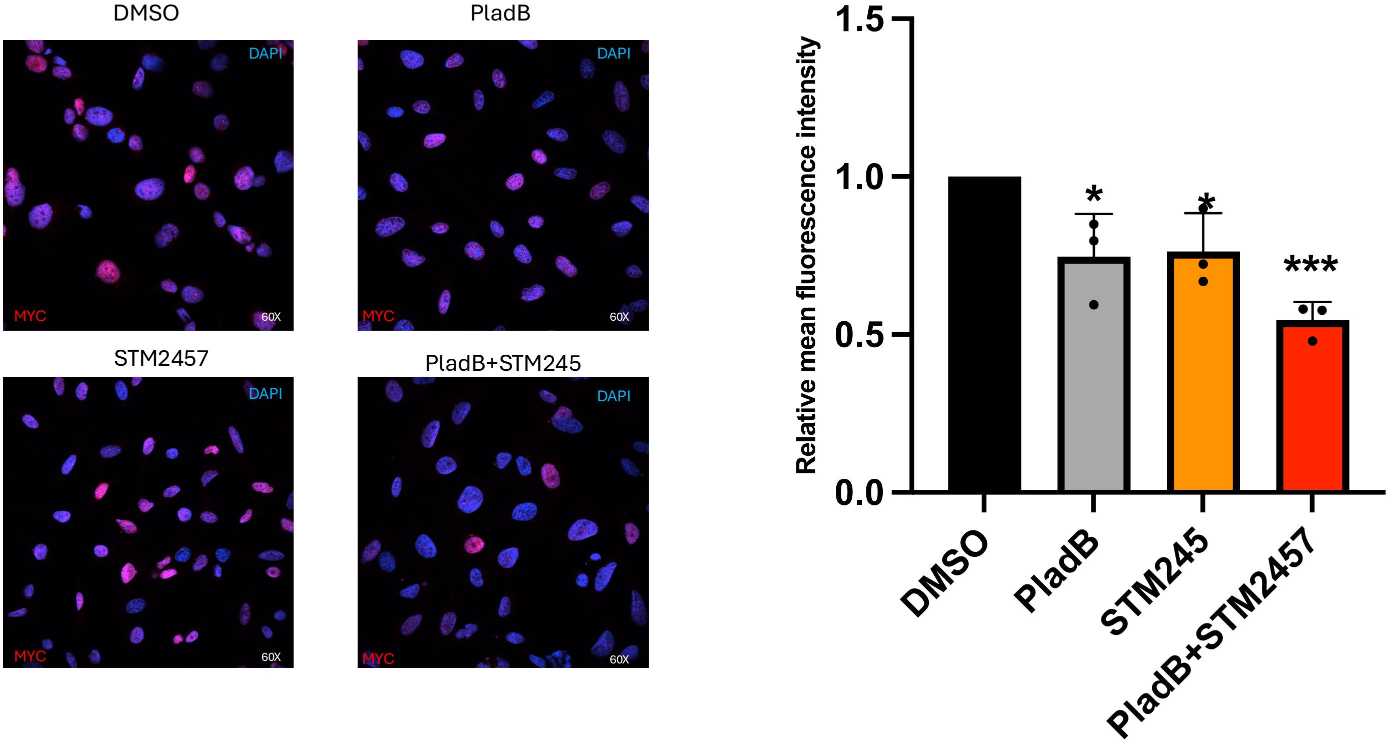


**Supplementary Figure 8: Early reduction in MYC protein levels following combined inhibition of METTL3 and splicing.** Left, representative immunofluorescence images of MYC in cells treated for 24 h with DMSO, PladB, STM2457, or a combination of PladB and STM2457. MYC is shown in red, and nuclei are counterstained with DAPI (blue). Images were acquired at 60× magnification. Right, quantification of MYC fluorescence intensity following 24 h of treatment, normalized to the DMSO control. Data represent three independent biological replicates, with 10 fields of view acquired per replicate. Fluorescence intensity measurements across the 10 fields were averaged to obtain a single value per biological replicate. Error bars represent variability across the three independent biological replicates. Statistical significance was determined using Student’s t-test by comparing each treatment condition with the DMSO control. *$P < 0.05$, **$P < 0.01$, ***$P < 0.001$.

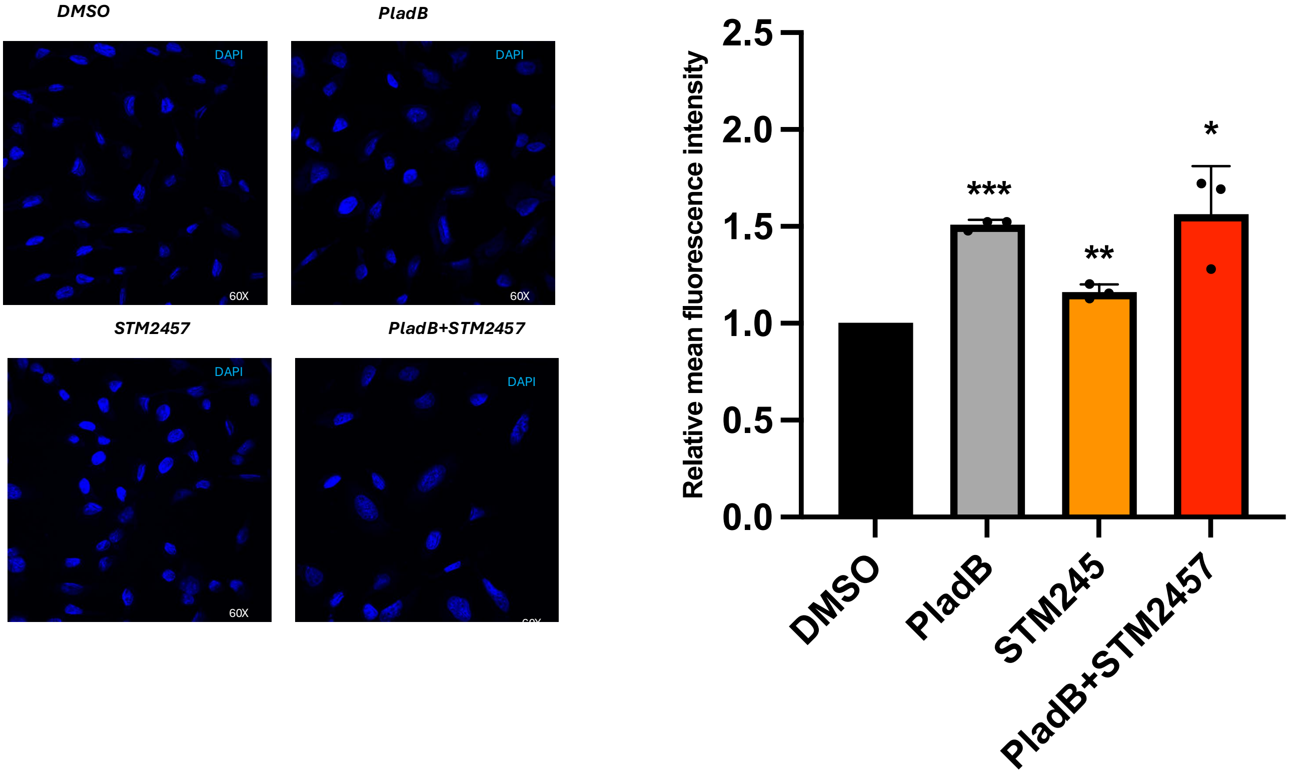


**Supplementary Figure 9: Changes in nuclear morphology following 24 h of METTL3 and splicing inhibition.** Left, representative fluorescence images of DAPI-stained nuclei (blue) after 24 h of treatment with DMSO, PladB, STM2457, or PladB+STM2457. Images were acquired at 60× magnification. Right, quantification of nuclear area at 24 h obtained by inmunofluorescence, normalized to the DMSO-treated condition. Data represent three independent replicates, with 10 independent fields of view acquired per replicate. Measurements from the 10 acquisitions were pooled to calculate the mean value for each replicate. Error bars represent variability across the three independent replicates. Statistical significance was determined using Student’s t-test by comparing each treatment condition with the DMSO control. *$P < 0.05$, **$P < 0.01$, ***$P < 0.001$.
